# Elevated taurine reprograms glucose metabolism in ovarian cancer precursor cells

**DOI:** 10.64898/2026.12.22.776189

**Authors:** Emily Hyde, Teagan Polotaye, Daniel Centeno, M. Elena Díaz-Rubio, Xiaoyang Su, Marcin Iwanicki, Matthew J. McBride

## Abstract

Taurine, an abundant non-proteogenic amino sulfonic acid, is a broad regulator of cellular metabolism and has been implicated in tumor progression and multidrug resistance. Ovarian tumors accumulate taurine, and modeling these concentrations in fallopian tube epithelial cells expressing mutant p53^R175H^ (FNE-mp53) protects against cisplatin-induced DNA damage. Here, we show that cytoprotective taurine concentrations confer a distinct metabolic phenotype, altering pool sizes and flux through key drug resistance-promoting pathways. Stable isotope tracing revealed an absence of *de novo* taurine synthesis from cysteine, indicating that intracellular taurine pools are controlled by uptake from extracellular supply. This elevation in taurine reversed the increased flux of glutathione synthesis associated with cisplatin treatment, consistent with lowering cisplatin-induced oxidative stress and DNA damage. The increased taurine supply reduced glycolytic flux and redirected glucose carbons toward nucleotide synthesis, increasing capacity that could support DNA damage repair. Yet taurine did not alter sensitivity to the ferroptosis inducer RSL3, identifying ferroptosis induction as a potential means of overcoming taurine-driven resistance. These results define the metabolic consequences of a taurine-rich microenvironment in ovarian cancer and point to metabolic vulnerabilities of taurine-associated drug resistance.

## Introduction

Taurine is a conditionally essential amino sulfonic acid that is ubiquitous in mammalian tissues. Though non-proteogenic, taurine has roles in many cellular and physiological processes, acting as a broad regulator of metabolic homeostasis. At the cellular level, taurine has been shown to play a role in cell volume regulation, mitochondrial function and energy metabolism, redox balance, calcium homeostasis, and cell signaling (El Idrissi and Trenkner 2003; Lambert et al. 2015; Schaffer and Kim 2018; Seidel et al. 2019). Taurine also undergoes diverse metabolic transformations, generating aminoacyltaurines, N-acyltaurines, and N-oxidized taurines, which have been identified in normal tissues and catalogued across the mammalian dark metabolome (Ito et al. 2018; MacArthur et al. 2026; Reilly et al. 2007).

Both dietary sources and endogenous biosynthesis maintain the taurine pool within the body. Estimated taurine intake is 40-400 mg daily, but as a commonly taken dietary supplement, this intake can get as high as 3,000 mg per day (Santulli et al. 2023). Alternatively, taurine can be synthesized primarily in the liver, as well as the kidneys, brain, adipocytes, mammary glands, and testis. Oxidation of cysteine by cysteine dioxygenase (CDO) produces cysteine sulfinic acid. Cysteine sulfinic acid is preferentially decarboxylated to hypotaurine, typically by cysteine sulfinic acid decarboxylase (CSAD) or alternatively by glutamic acid decarboxylases. While hypotaurine has been shown to have its own metabolic functions, the majority is readily oxidized to taurine enzymatically by the NAD(P)H-dependent flavin-containing monooxygenase 1 (FMO1) in the liver or hypotaurine dehydrogenase in other tissues (Veeravalli et al. 2020). Cysteine sulfinic acid can also be spontaneously oxidized to cysteic acid, which can be decarboxylated to taurine by CSAD (Beine et al. 2026).

As one of the most abundant free amino acids in the body, taurine concentrations range from 2 to 50mM across human tissue type (Jacobsen and Smith 1968). These high intracellular concentrations are maintained by taurine transporters, primarily SLC6A6, across a steep concentration gradient against plasma, averaging about 50uM (Trautwein and Hayes 1990). In addition to its many roles in healthy tissues, SLC6A6-mediated taurine uptake is emerging as a potential pro-tumor dependency (Liu et al. 2025). Taurine concentrations are frequently altered within tumor tissue (Reznik et al. 2018), and upregulation of SLC6A6 has been associated with tumor progression in several cancer types, including breast, gastric, and colorectal (Cai et al. 2026; Cao et al. 2024; Yasunaga and Matsumura 2014). Similar findings have been observed in the tumor microenvironment, where SLC6A6-mediated taurine uptake into cancer cells altered tumor growth and immune landscape (Cao et al. 2024). Taurine itself has been shown to activate mitogenic signaling pathways like mTOR, MEK/ERK, and p53 (Centeno et al. 2024; Chang et al. 2014). Previously, our lab identified taurine as one of the most abundant free amino acids in ovarian cancer patient ascites, and modeling these ovarian tumor-relevant taurine concentrations using cisplatin-naïve fallopian tube epithelial cells expressing mutant p53^R175H^ (FNE-mp53) protected against cisplatin-induced DNA damage (Centeno et al. 2024). However, the metabolic effects of taurine-rich cancer cells remain poorly understood.

In this study, we use this cisplatin-naïve FNE-mp53 model to characterize the metabolic phenotype induced by elevated taurine. Specifically, we demonstrate intracellular taurine concentrations are maintained by uptake as opposed to *de novo* synthesis from cysteine. These taurine concentrations reversed the cisplatin-induced glutathione redox flux without affecting sensitivity to ferroptosis. We also show high taurine blocks flux through glycolysis and shunts carbon flow towards nucleotide synthesis. Overall, these data provide a clearer picture of the metabolic effects of a taurine-rich microenvironment and reveal potential metabolic vulnerabilities in cells utilizing taurine-mediated treatment resistance.

## Materials and Methods

### Cell Culture

Fallopian tube non-ciliated epithelial cells expressing mutant p53^R175H^ (FNE-m-p53) were cultured in either DMEM/F12 (Gibco, 11320) with 5% fetal bovine serum (FBS) (Gibco) and 1% penicillin/streptomycin (Gibco) or in a 1:1 ratio of DMEM/F12 (HiMedia, Kennett Square, PA, USA) alongside Medium 199 (HiMedia), 2% heat-inactivated fetal bovine serum (HI-FBS; Sigma-Aldrich, Burlington, MA, USA), 1% penicillin–streptomycin (VWR), 0.5 ng/mL of beta-estradiol (US Biological, Salem, MA, USA), 0.2 pg/mL of triiodothyronine (Sigma-Aldrich), 0.025 µg/mL all-trans retinoic acid (Beantown Chemical, Hudson, NH, USA), 14 µg/mL of insulin (Sigma-Aldrich), 0.5 ng/mL of EGF (Peprotech, Cranbury, NJ, USA), 0.5 µg/mL hydrocortisone (Sigma-Aldrich), and 25 ng/mL of cholera toxin (Sigma-Aldrich, Burlington, MA, USA). Cells were maintained at 37°C in a humidified atmosphere with 5% CO_2_ and screened for mycoplasma every 3-6 months.

### Global metabolomics analysis by LC-MS

Cells were plated in 6-well plates and cultured in 160 mM taurine (Sigma Aldrich, T0625) or control. Intracellular metabolites from cells in 6-well plates were extracted in 600 µL of cold methanol:water with 1 mM N-ethylmaleimide (NEM). The cell extracts were centrifuged at 4°C for 30 min at 16,000 x g and supernatant transferred to LC-MS vials. The metabolite extract was analyzed by hydrophilic interaction chromatography (HILIC) coupled to an Orbitrap IQ-X mass spectrometer (Thermo) by electrospray ionization. The LC separation was by a XBridge Premier BEH Amide VanGuard FIT column (150 mm x 2.1 mm, 2.5 µM particle size, Waters, 186009933) with a gradient of solvent A (95%:5% H_2_O:acetonitrile with 20 mM acetic acid, 40 mM ammonium hydroxide, pH 9.4) and solvent B (20%:80% H_2_O:acetonitrile with 20 mM acetic acid, 40 mM ammonium hydroxide, pH 9.4). The gradient was 0 min, 100% B; 3 min, 100% B; 3.2 min, 90% B; 6.2 min, 90% B; 6.5 min, 80% B; 10.5 min, 80% B; 10.7 min, 70% B; 13.5 min, 70% B; 13.7 min, 45% B; 16 min, 45% B; 16.5 min, 100% B; and 22 min, 100% B. The injection volume was 5 µL, flow rate was 300 μl per min, column temperature was 25 °C, and the autosampler temperature was 4 °C. MS scans had a resolution of 140,000 at m/z 200 and a scan range of 70-1,000 m/z and were run in both positive and negative ion mode. Quantification of metabolites was performed using El-MAVEN (Elucidata) using 5 ppm ion extraction window, minimum peak intensity of 1 x 10^5^ ions, and minimum signal to background blank ratio of 2.

### Stable isotope tracing

*Cystine tracing*. Cells in 6-well plate were cultured with 160 mM taurine and/or 10 µM cisplatin (MedChemExpress, HY-17394) for 72 hours. For the final 24 hours of treatment, cells were cultured in cystine-free media containing 127 µM ^13^C_6_,^15^N_2_-L-cystine (Cambridge Isotope Laboratories, CNLM-4244-H-PK). Intracellular metabolites were extracted and analyzed by our LC-MS method previously described, and standard curves using external standards were generated for absolute concentration measurements. Production fluxes were calculated using the following equation:

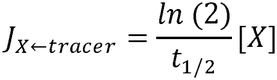

where [*X*] is the absolute concentration of the metabolite of interest and *t*_*1/2*_ in the labeling half-time. *Glucose tracing*. Cells in 6-well plate were cultured with 160 mM taurine and/or 10 µM cisplatin for 72 hours. For the final 3 hours of treatment, cells were cultured in glucose-free media containing 17.5 mM ^13^C_6_-D-glucose (Cambridge Isotope Laboratories, CLM-1396-PK). Metabolites were extracted and analyzed by our LC-MS method previously described.

### Cell viability assay

Cells were plated in 12-well plates and let to adhere overnight. Cells were then supplemented with 100 mM taurine and/or treated with vehicle (0.3% DMSO), 10 µM cisplatin, 1 µM RSL3 (MedChemExpress HY-100218A), or 10 µM ferrostatin-1 (MedChemExpress HY-100579), for 72 hours. Cells were then fixed with 10% trichloroacetic acid (TCA) at 4°C for 30 minutes and gently washed twice with distilled water. The plates were dried, stained with Sulforhodamine B (SRB) dye, incubated at room temperature for 30 minutes, and washed twice with 1% acetic acid. The plates were dried, SRB dye dissolved in Tris base pH 10.5 solution and 510 nm absorbance measured by microplate reader. Cell viability was calculated relative to unsupplemented vehicle cells.

### Taurine and lactate detection

Following 72h taurine supplementation at indicated doses, water soluble metabolites were extracted and analyzed by HILIC as previously described coupled to a QTRAP 6500+ (Sciex) mass spectrometer with electrospray ionization. MS scans were obtained in negative mode ionization with corresponding parent ion, daughter ion, and retention time at 124 m/z, 80 m/z, 5.7 min for taurine and 89 m/z, 43 m/z, and 3.9 min for lactate. Curtain gas (CUR) was at 40, collision gas (CAD) at Medium, ion spray voltage (IS) at 1600 Volts, temperature (TEM) at 350 °C, ion source gas 1 (GS1) at 30 and ion source gas 2 (GS2) at 50. Quantification of metabolites was performed using Analyst® 1.6.3 software.

### Statistical analysis

All data are shown as mean ± SEM. For comparisons of two groups, statistical significance was calculated using a two-tailed, unpaired Student’s t test. For comparison of multiple treatment groups, one-way ANOVA with Dunnett’s multiple comparison test was carried out. All statistical analysis was performed using GraphPad Prism (version 11).

## Results

### Taurine supplementation induces global metabolic changes in fallopian tube cells expressing mutant p53^R175H^

To assess the effects of high exogenous taurine on cellular metabolism, we supplemented ovarian cancer precursor cells, FNE-mp53, with taurine doses that model intracellular concentrations observed in ovarian tumors (Centeno et al. 2024). Analysis of over 150 water-soluble metabolites by liquid chromatography-mass spectrometry revealed a distinct global metabolic phenotype of cells under high taurine (Fig. 1A). This unique phenotype was characterized by the pool size changes of over 40 individual metabolites, with taurine being the most increased metabolite under supplementation (Fig. 1B). In addition, we observe pool size changes of glycolytic intermediates, antioxidants, and nucleotides (Fig. 1C). We were also able to detect novel taurine-derived metabolites within the mammalian “dark metabolome” (MacArthur et al. 2026) all of which were at significantly higher levels in supplemented cells compared to control (Fig. 1D). Identification of these compounds following taurine supplementation strongly suggests that their abundance is, at least in part, governed by substrate availability and mass action (McBride et al. 2024). Taken together, our experiments characterize the metabolic effects of taurine supplementation of FNE-mp53 cells.

**Figure 1.**
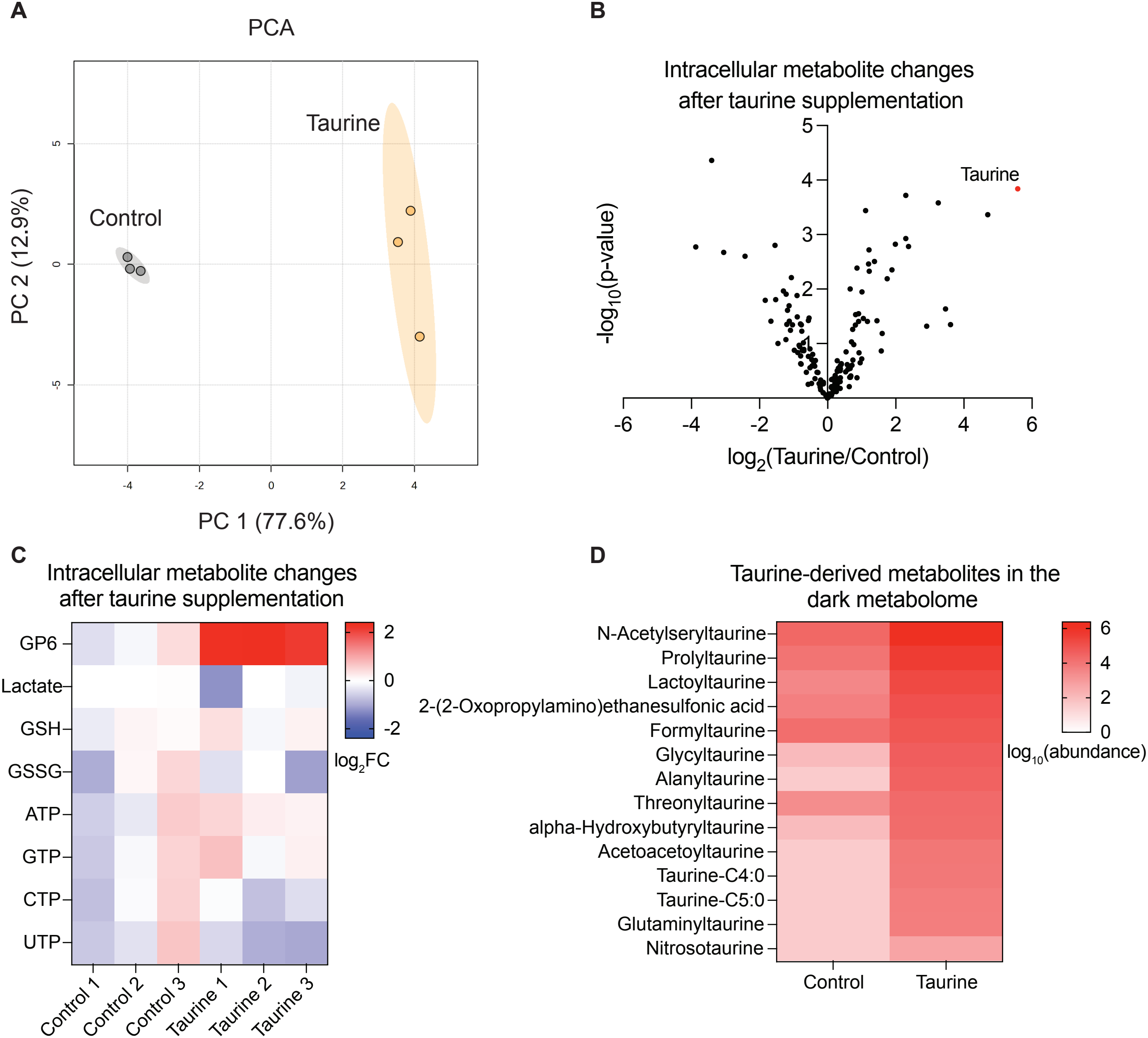
Taurine supplementation induces global metabolic changes in fallopian tube cells expressing mutant p53^R175H^. (A) Principal component analysis (PCA) plot and (B) volcano plot of intracellular water-soluble metabolite levels quantified by LC-MS in FNE-m-p53 cells after 72h taurine supplementation (160 mM) (n = 3). (C) Heatmap of key metabolites after 72h taurine supplementation (160 mM) (n = 3). (D) Heatmap of taurine-derived metabolites within the dark metabolome after 72h taurine supplementation (160 mM) (n = 3). P value by unpaired t test and replicates (n) indicated.

### Taurine reverses cisplatin-induced glutathione synthesis

As a conditionally essential amino acid, taurine can be obtained by both dietary sources and *de novo* synthesis. In its biosynthetic pathway, cysteine produced through transsulfuration undergoes a series of enzymatic reacts to yield taurine. Given taurine’s contribution to cellular antioxidant defenses (Lambert et al. 2015; Schaffer and Kim 2018; Seidel et al. 2019), we hypothesized that taurine supplementation would decrease its *de novo* synthesis, supporting carbon flow towards glutathione synthesis and increasing antioxidant capacity against DNA damaging agents. To investigate this, we conducted stable isotope tracing using ^13^C_6_,^15^N_2_-cystine under high taurine and/or cisplatin treatment (Fig. 2A)(Shakil and McBride 2026). While intracellular cysteine reached steady-state labeling of over 90%, no taurine labeling was detected in any of the four groups, indicating a lack of active *de novo* taurine synthesis in FNE-mp53 cells (Fig. 2B-C). Treatment with cisplatin increased flux through both the reduced and oxidized forms of glutathione, consistent with the induction of oxidative stress by the DNA damaging agent (Fig. 2D-E). However, taurine supplementation reversed the increased GSH and GSSG flux caused by cisplatin (Fig. 2D-E). These data are consistent with decreased cisplatin-induced DNA damage under taurine supplementation and suggests taurine supplementation protects against oxidative stress-driven cell death.

**Figure 2.**
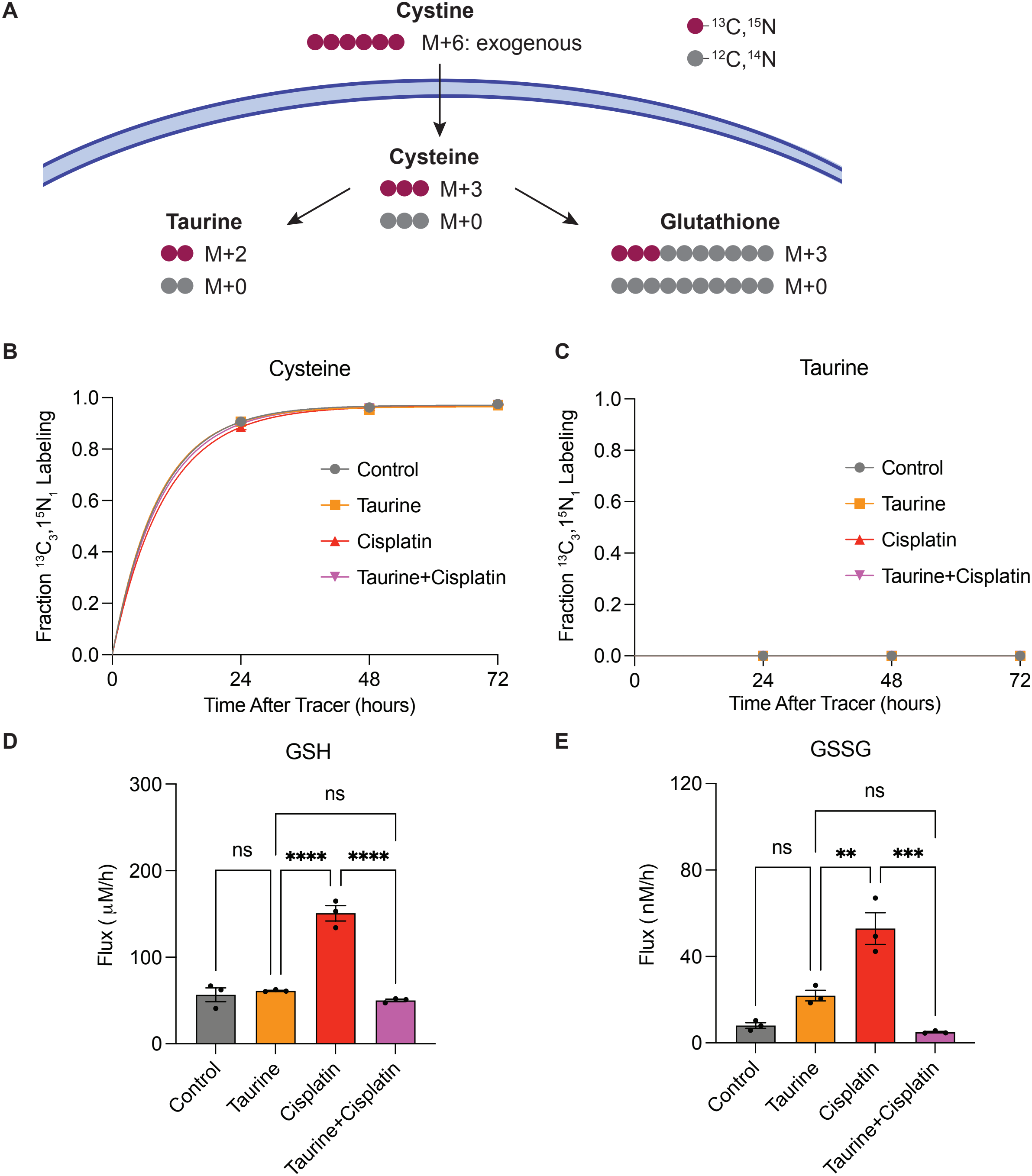
Taurine reverses cisplatin-induced glutathione synthesis. (A) Schematic of ^13^C_6_,^15^N_2_ -L-cystine tracing experiment in FNE-m-p53 cells. Fractional isotope labeling quantified by LC-MS of (B) cysteine and (C) taurine after 24h with tracer and 72h untreated control, taurine supplementation (160 mM), cisplatin treatment (10 μM), or combination (n = 3). Production flux of (D) glutathione and (E) glutathione disulfide 72h after control, taurine supplementation, cisplatin treatment, or combination (n = 3). All data are reported as mean ± SEM, p-value by one-way ANOVA and replicates (n) indicated. * denotes p < 0.05, ** denotes p < 0.05, *** denotes p < 0.001, **** denotes p < 0.0001. Data in (B-C) are fitted to a one-phase association exponential curve.

### Taurine-protected cells remain sensitive to ferroptosis induction

The observed effects on glutathione flux are consistent with previous studies describing taurine’s role in cellular redox homeostasis (Lambert et al. 2015; Schaffer and Kim 2018; Seidel et al. 2019). Therefore, we hypothesized FNE-mp53 cells supplemented with taurine may have a decreased sensitivity to ferroptosis inducers and, therefore, decreased sensitivity to cisplatin. While cisplatin canonically induces apoptosis (Galluzzi et al. 2012), cisplatin’s potential to cause ferroptosis, as well as taurine’s ability to protect from ferroptosis, was unclear. To confirm the ability of cisplatin to induce ferroptosis, we co-treated cells with cisplatin and ferrostatin-1, an established ferroptosis inhibitor (Dixon et al. 2012). While ferrostatin rescued cell viability against RAS-selective lethal 3 (RSL3), a glutathione peroxidase 4 (GPX4) inhibitor and ferroptosis inducer (Yang et al. 2014), ferrostatin was unable to mitigate effects of cisplatin (Fig. 3A). These data indicate that cell death induced by cisplatin occurs independently of ferroptosis. We next investigated whether high taurine can protect against ferroptosis induction. Despite its reported antioxidant capacity, high taurine was unable to rescue from RSL3 cytotoxicity (Fig. 3B), indicating that intracellular taurine levels to not modulate ferroptosis sensitivity. Our data demonstrate that taurine-mediated cisplatin resistance is not driven by pathways related to antioxidant activation but rather suggest DNA damage repair pathway activation as a more likely protection mechanism. Furthermore, these results suggest that combination of cisplatin and antioxidant inhibitors might further sensitize cells with high intracellular taurine concentration.

**Figure 3.**
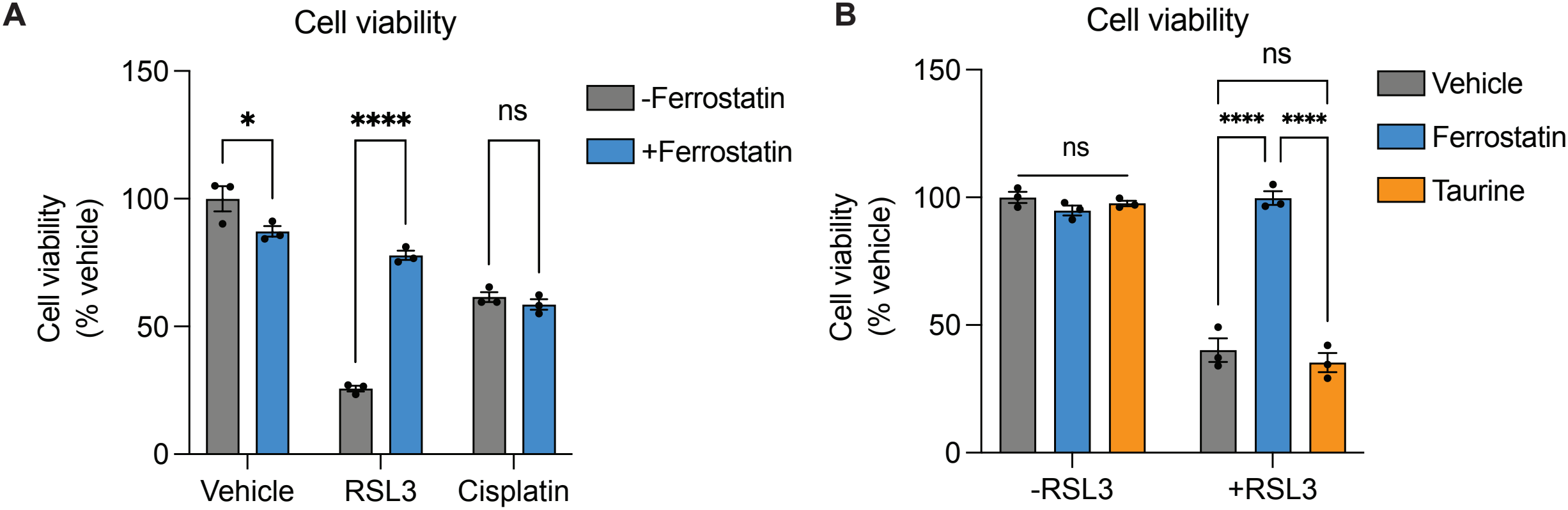
Taurine-protected cells remain sensitive to ferroptosis induction. (A) FNE-m-p53 cell viability 72h after vehicle, RSL3 (1 μM), or cisplatin (10 μM), with or without ferrostatin (10 μM) (n = 3). (B) FNE-m-p53 cell viability 72h after vehicle, ferrostatin (10 μM), or taurine (100 mM), with or without RSL3 (1 μM) (n = 3). All data are reported as mean ± SEM, p-value by one-way ANOVA and replicates (n) indicated. * denotes p < 0.05, ** denotes p < 0.05, *** denotes p < 0.001, **** denotes p < 0.0001.

### Taurine supplementation supports glycolytic shunts and increases *de novo* nucleotide synthesis

Our initial global metabolic analysis shows glucose 6-phosphate as one of the most significantly increased metabolites under taurine supplementation (Fig. 1C). This, in conjunction with a depletion of lactate, supports our previous finding that high taurine inhibits glycolysis (Centeno et al. 2024). Indeed, taurine supplementation depletes lactate dose-dependently, supporting glycolytic flux inhibition (Fig. 4A-B). We hypothesized that high taurine inhibits glycolysis flux to support carbon flow towards *de novo* nucleotide synthesis through the pentose phosphate pathway, increasing capacity for DNA damage repair. To investigate this, we conduced stable isotope tracing using ^13^C_6_-glucose and observed the rate of labeling into glycolytic intermediates and nucleotides. We observed decreased labeling in all glycolytic intermediates, namely the end products pyruvate and lactate, under conditions of high taurine regardless of cisplatin treatment (Fig. 4C). This coincided with increased labeling into all free nucleotides (Fig. 4D). These data are consistent with the hypothesis that high taurine reroutes glucose carbon flow towards the glycolytic shunt that supports *de novo* nucleotide synthesis, suggesting increased nucleotide synthesis capacity as the mechanism of taurine protection against cisplatin-induced DNA damage.

**Figure 4.**
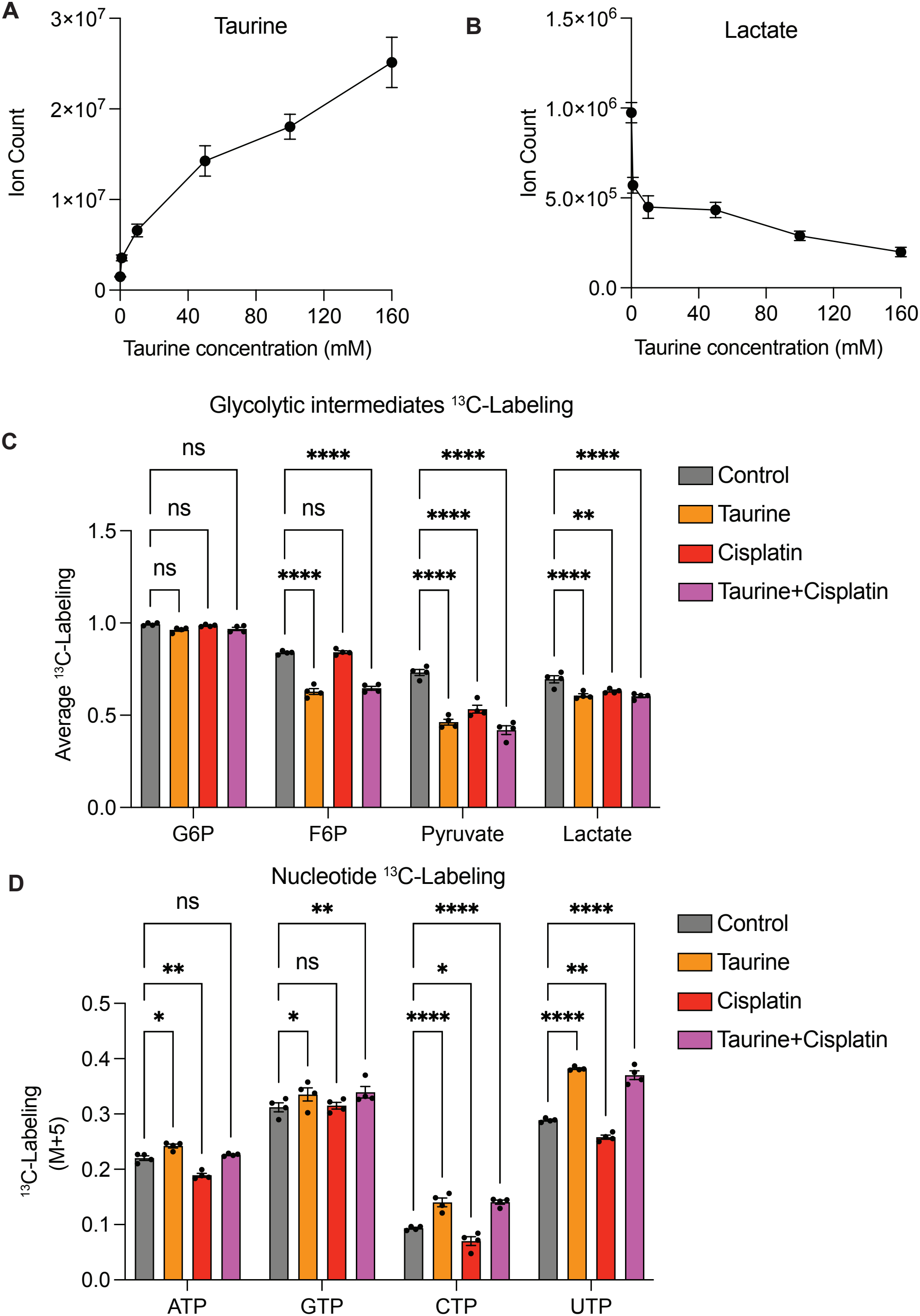
Taurine supplementation supports glycolytic shunts and increases *de novo* nucleotide synthesis. (A) Taurine and (B) lactate abundance quantified by LC-MS/MS 72h after indicated taurine doses (n = 4). (C) Glycolytic intermediates and (D) free nucleotide fractional isotope labeling quantified by LC-MS after 3h with ^13^C_6_ -glucose tracer and 72h with taurine (160 mM), cisplatin (10 μM), or combination, relative to untreated control (n = 4). Replicates (n) indicated. All data are reported as mean ± SEM, p-value by two-way ANOVA and replicates (n) indicated. * denotes p < 0.05, ** denotes p < 0.05, *** denotes p < 0.001, **** denotes p < 0.0001.

## Discussion

Given taurine’s high abundance across several healthy and tumor tissues, understanding the metabolic phenotype conferred by high taurine is a critical knowledge gap these studies address. The complete lack of taurine labeling from ^13^C_6_,^15^N_2_-cystine tracing indicates that *de novo* taurine synthesis is inactive in FNE-mp53 cells, meaning intracellular taurine pools are maintained via transporter uptake. This finding is consistent with previous work reporting that SLC6A6 expression levels are highly correlated with intracellular taurine levels across over 800 human cancer cell lines (Colson et al. 2025). It also implicates SLC6A6 as a mechanistic driver of treatment resistance by high taurine in our ovarian cancer precursor cell line model, consistent with similar reports in several other cancer types (Cai et al. 2026; Cao et al. 2024; Yasunaga and Matsumura 2014). Restoring the taurine concentrations observed in metastatic ovarian cancer cells produced widespread changes to the global metabolome, supporting taurine as a broad metabolic regulator. We also observed an increase in numerous taurine-derived metabolites within the mammalian dark metabolome, consistent with their formation being controlled by substrate availability and mass action. Further characterization of these metabolites and their function is required to determine their role in the taurine-supplementation cytoprotective phenotype.

We hypothesized that taurine conferred cisplatin protection by increasing substrate availability for glutathione synthesis. However, given the lack of taurine labeling in this model, substrate competition between *de novo* taurine and glutathione synthesis is unlikely. Rather, these data suggest an alternative mechanism by which high taurine reduces the cisplatin-induced oxidative stress and subsequent glutathione synthesis. Taurine rescuing glutathione flux under cisplatin treatment is consistent with protection against cisplatin-induced DNA damage, but it is unclear if and how taurine affects reactive oxygen species (ROS) generation by cisplatin. Multiple studies report taurine supplementation increases expression and activity of enzymes involved in redox buffering (Abud et al. 2022; Ibrahim et al. 2020; Nonaka et al. 2001; Yildirim et al. 2007). Taurine has also been shown to directly neutralize oxidants at high *in vitro* concentrations (Cheong et al. 2013). Further, high taurine has been shown to reduce mitochondrial ROS generation following exposure to paclitaxel, a chemotherapy drug commonly used in combination with cisplatin to treat ovarian cancer (Penjweini et al. 2026). In this way, high taurine’s restoration of mitochondrial dysfunction following chemotherapy treatment may contribute to the reduced glutathione flux. Paired with the glycolysis inhibition, a restoration of mitochondrial function by high taurine would be consistent with our previous work showing that taurine supplementation promotes a low proliferation and reduced energy metabolic state (Centeno et al. 2024). Further validation is necessary to confirm whether decreased DNA damage or decreased ROS generation are the main drivers of the reversed glutathione flux.

Given the effects on glutathione synthesis by taurine supplementation, we investigated the ferroptosis sensitivity of taurine supplemented cells treated with cisplatin. As a naturally occurring antioxidant, glutathione acts as a primary defense against lipid peroxide accumulation from uncleared ROS. Under conditions where the glutathione buffering capacity is impaired, ferroptosis occurs as an apoptosis-independent form of regulated cell death. While several studies report cisplatin-driven ferroptosis (Dong et al. 2023; Du et al. 2021; Zhou et al. 2022), the lack of rescue by ferrostatin clearly demonstrates cisplatin cell death to be fully ferroptosis independent. Further, the lack of taurine protection against RSL3 eliminates ferroptosis inhibition as a mechanism for taurine protection against cisplatin. Erastin, an inhibitor of the system Xc- cystine/glutamate antiporter and known ferroptosis inducer, has been shown to deplete intracellular taurine in ovarian cancer cell lines (Kirkwood-Donelson et al. 2024), though taurine’s role in dictating erastin sensitivity was not investigated. While taurine may still exhibit antioxidant properties in this model, the effects of taurine supplementation on glutathione flux and cisplatin sensitivity can likely be attributed to a decrease in DNA damage accumulation.

One of the most prominent metabolic changes following taurine supplementation was the reprogramming of glucose catabolism. Specifically, glycolysis was blocked at the conversion of fructose 6-phosphate to fructose 1,6-bisphosphate by phosphofructokinase-1 (PFK-1), resulting in a significant accumulation of glucose 6-phosphate and depletion of lactate dose dependently. The observed pool size changes coincided with a significant decrease in labeling from ^13^C_6_-glucose across all glycolytic intermediates, supporting the conclusion that high taurine blocks glycolytic flux. These data directly support our previous finding that high taurine activates TP53-induced glycolysis and apoptosis regulator (TIGAR), a fructose-2,6-bisphosphate bisphosphatase that subsequently decreases PFK-1 activity (Centeno et al. 2024). Our findings regarding taurine-associated glycolysis reprogramming appear to be context-dependent. In leukemia, blocking SLC6A6-mediated taurine uptake was shown to block glycolysis and impair leukemia stem cell function (Sharma et al. 2025). These reports add to the variety of energy metabolism phenotypes exogenous taurine can confer across different cancer types.

The observed decrease in glucose catabolism through glycolysis coincided with an increase in free nucleotide labeling from ^13^C_6_-glucose. This labeling was seen in the M+5 isotopologue, supporting that high taurine shunts glucose carbon flow toward the pentose phosphate pathway, ultimately increasing cellular capacity for *de novo* nucleotide synthesis. This increased nucleotide synthesis may support repair of cisplatin-induced DNA damage. These data support the previous findings that high taurine increases cellular capacity for DNA damage repair by activating p53-dependent DNA damage response signaling, as well as increasing expression of DNAPK, ATM, and ATR (Centeno et al. 2024). Our findings here are also consistent with reports connecting taurine availability and aging, specifically that taurine supplementation increased health and life span in mice, and that circulating taurine concentrations decrease with age in mice, monkeys, and humans (Singh et al. 2023). In this model, taurine supplementation decreased DNA damage, as well as protected against telomerase deficiency, mechanistically distinct but perhaps not mutually exclusive from our proposed model here.

Overall, we show that restoring the taurine levels observed in ovarian tumors in cisplatin-naïve FNE-mp53 cells *in vitro* confers a distinct metabolic phenotype that blocks cisplatin-induced DNA damage, namely through effects on glucose catabolism and nucleotide synthesis. These effects reverse cisplatin-induced glutathione flux but do not affect sensitivity to ferroptosis, suggesting ferroptosis inducers as a potential approach to treating metastatic ovarian cancer cells with acquired cisplatin resistance. These studies provide a thorough characterization of the metabolic effects of taurine supplementation and rationale for future metabolism-targeting therapeutic strategies.

## Acknowledgements

We are grateful to members of the McBride and Iwanicki groups for insightful discussions and the members of the Metabolomics Shared Resource at Rutgers Cancer Institute for assistance with metabolomics analysis.

## Author contributions

Conceptualization, E.H., M.I., M.J.M; investigation, E.H., T.P., D.C., M.E.D., X.S.; formal analysis, E.H., M.J.M; writing-original draft, E.H.; writing-review and editing, E.H., X.S., M.I., M.J.M; funding acquisition, M.J.M.

## Data availability

LC-MS metabolomics data will be deposited at the National Metabolomics Data Repository.

## Declaration of generative AI and AI-assisted technologies in the manuscript preparation process

During the preparation of this work the authors used Heureka Bench for text editing. After using this tool/service, the authors reviewed and edited the content as needed and take full responsibility for the content of the published article.

## References

Abud GF, De Carvalho FG, Batitucci G, Travieso SG, Bueno Junior CR, Barbosa Junior F, Marchini JS, de Freitas EC (2022) Taurine as a possible antiaging therapy: A controlled clinical trial on taurine antioxidant activity in women ages 55 to 70. Nutrition 101:111706

Beine BJ, Castellano M, Fiamoncini J, Hiller K (2026) Taurine supplementation at the crossroads of metabolism, inflammation and aging: Mechanistic and nutritional perspectives. Food Funct 17 (13):5880–5904

Cai P, Liu X, Lin M, Xie S, Yuan L, Lin Z, Zhang Y, Cai S (2026) The taurine-slc6a6 axis promotes breast cancer progression by alleviating oxidative stress and accelerating cell cycle progression. Cells 15 (2)

Cao T, Zhang W, Wang Q, Wang C, Ma W, Zhang C, Ge M, Tian M, Yu J, Jiao A, Wang L, Liu M, Wang P, Guo Z, Zhou Y, Chen S, Yin W, Yi J, Guo H, Han H, Zhang B, Wu K, Fan D, Wang X, Nie Y, Lu Y, Zhao X (2024) Cancer slc6a6-mediated taurine uptake transactivates immune checkpoint genes and induces exhaustion in cd8(+) t cells. Cell 187 (9):2288–2304.e2227

Centeno D, Farsinejad S, Kochetkova E, Volpari T, Gladych-Macioszek A, Klupczynska-Gabryszak A, Polotaye T, Greenberg M, Kung D, Hyde E, Alshehri S, Pavlovic T, Sullivan W, Plewa S, Vakifahmetoglu-Norberg H, Monsma FJ, Jr., Muller PAJ, Matysiak J, Zaborowski MP, DiFeo A, Norberg E, Martin LA, Iwanicki M (2024) Modeling of intracellular taurine levels associated with ovarian cancer reveals activation of p53, erk, mtor and DNA-damage-sensing-dependent cell protection. Nutrients 16 (12)

Chang C-Y, Shen C-Y, Kang C-K, Sher Y-P, Sheu WHH, Chang C-C, Lee T-H (2014) Taurine protects hk-2 cells from oxidized ldl-induced cytotoxicity via the rosmediated mitochondrial and p53-related apoptotic pathways. Toxicology and Applied Pharmacology 279 (3):351–363

Cheong SH, Moon SH, Lee SJ, Kim SH, Chang KJ (2013) Antioxidant and DNA protection effects of taurine by electron spin resonance spectroscopy. Adv Exp Med Biol 776:167–177

Colson C, Wang Y, Atherton J, Dahiya NR, Kharaghani D, Su X (2025) Slc45a4 encodes a peroxisomal putrescine transporter that promotes gaba de novo synthesis. Nat Commun 16 (1):10198

Dixon SJ, Lemberg KM, Lamprecht MR, Skouta R, Zaitsev EM, Gleason CE, Patel DN, Bauer AJ, Cantley AM, Yang WS, Morrison B, 3rd, Stockwell BR (2012) Ferroptosis: An iron-dependent form of nonapoptotic cell death. Cell 149 (5):1060–1072

Dong XQ, Chu LK, Cao X, Xiong QW, Mao YM, Chen CH, Bi YL, Liu J, Yan XM (2023) Glutathione metabolism rewiring protects renal tubule cells against cisplatin-induced apoptosis and ferroptosis. Redox Rep 28 (1):2152607

Du J, Wang X, Li Y, Ren X, Zhou Y, Hu W, Zhou C, Jing Q, Yang C, Wang L, Li H, Fang L, Zhou Y, Tong X, Wang Y (2021) Dha exhibits synergistic therapeutic efficacy with cisplatin to induce ferroptosis in pancreatic ductal adenocarcinoma via modulation of iron metabolism. Cell Death Dis 12 (7):705

El Idrissi A, Trenkner E (2003) Taurine regulates mitochondrial calcium homeostasis. Adv Exp Med Biol 526:527–536

Galluzzi L, Senovilla L, Vitale I, Michels J, Martins I, Kepp O, Castedo M, Kroemer G (2012) Molecular mechanisms of cisplatin resistance. Oncogene 31 (15):1869–1883

Ibrahim MA, Eraqi MM, Alfaiz FA (2020) Therapeutic role of taurine as antioxidant in reducing hypertension risks in rats. Heliyon 6 (1):e03209

Ito T, Okazaki K, Nakajima D, Shibata D, Murakami S, Schaffer S (2018) Mass spectrometry-based metabolomics to identify taurine-modified metabolites in heart. Amino Acids 50 (1):117–124

Jacobsen JG, Smith LH (1968) Biochemistry and physiology of taurine and taurine derivatives. Physiol Rev 48 (2):424–511

Kirkwood-Donelson KI, Jarmusch AK, Bortner CD, Merrick BA, Sinha BK (2024) Metabolic consequences of erastin-induced ferroptosis in human ovarian cancer cells: An untargeted metabolomics study. Front Mol Biosci 11:1520876

Lambert IH, Kristensen DM, Holm JB, Mortensen OH (2015) Physiological role of taurine--from organism to organelle. Acta Physiol (Oxf) 213 (1):191–212

Liu R, Li X, Hua Z, Liu Z, Wang Z, Li X (2025) Taurine and cancer: Biological properties and multifaceted roles in cancer progression. Biochim Biophys Acta Rev Cancer 1880 (5):189403

MacArthur MR, Raeber J, Lu W, Qiang H, Schueppert AV, Ayres LB, Cordova RA, Neinast MD, Leiva E, Pham VN, AbuSalim JE, Jankowski CSR, Samarah LZ, Roichman A, Peace CG, Ivanov DG, Renzo GL, Oschmann AM, Ayroles JF, Mitchell SJ, Xing X, Olszewski K, Kim H, Rabinowitz JD, Skinnider MA (2026) Mapping the mammalian dark metabolome by in vivo isotope tracing. bioRxiv

McBride MJ, Hunter CJ, Zhang Z, TeSlaa T, Xu X, Ducker GS, Rabinowitz JD (2024) Glycine homeostasis requires reverse shmt flux. Cell Metab 36 (1):103–115.e104

Nonaka H, Tsujino T, Watari Y, Emoto N, Yokoyama M (2001) Taurine prevents the decrease in expression and secretion of extracellular superoxide dismutase induced by homocysteine: Amelioration of homocysteine-induced endoplasmic reticulum stress by taurine. Circulation 104 (10):1165–1170

Penjweini R, Link KA, Su J, Sackett DL, Knutson JR (2026) In vitro effects of taurine on taxol-induced mitochondrial dysfunction. Proc SPIE Int Soc Opt Eng 13856

Reilly SJ, O’Shea EM, Andersson U, O’Byrne J, Alexson SE, Hunt MC (2007) A peroxisomal acyltransferase in mouse identifies a novel pathway for taurine conjugation of fatty acids. Faseb j 21 (1):99–107

Reznik E, Luna A, Aksoy BA, Liu EM, La K, Ostrovnaya I, Creighton CJ, Hakimi AA, Sander C (2018) A landscape of metabolic variation across tumor types. Cell Syst 6 (3):301–313.e303

Santulli G, Kansakar U, Varzideh F, Mone P, Jankauskas SS, Lombardi A (2023) Functional role of taurine in aging and cardiovascular health: An updated overview. Nutrients 15 (19)

Schaffer S, Kim HW (2018) Effects and mechanisms of taurine as a therapeutic agent. Biomol Ther (Seoul) 26 (3):225–241

Seidel U, Huebbe P, Rimbach G (2019) Taurine: A regulator of cellular redox homeostasis and skeletal muscle function. Mol Nutr Food Res 63 (16):e1800569

Shakil MS, McBride MJ (2026) The methionine-mitochondria axis in cancer: Metabolic cross-talk and therapeutic vulnerabilities. Curr Pharmacol Rep 12 (1):38

Sharma S, Rodems BJ, Baker CD, Kaszuba CM, Franco EI, Smith BR, Ito T, Swovick K, Welle K, Zhang Y, Rock P, Chaves FA, Ghaemmaghami S, Calvi LM, Ganguly A, Burack WR, Becker MW, Liesveld JL, Brookes PS, Munger JC, Jordan CT, Ashton JM, Bajaj J (2025) Taurine from tumour niche drives glycolysis to promote leukaemogenesis. Nature 644 (8075):263–272

Singh P, Gollapalli K, Mangiola S, Schranner D, Yusuf MA, Chamoli M, Shi SL, Lopes Bastos B, Nair T, Riermeier A, Vayndorf EM, Wu JZ, Nilakhe A, Nguyen CQ, Muir M, Kiflezghi MG, Foulger A, Junker A, Devine J, Sharan K, Chinta SJ, Rajput S, Rane A, Baumert P, Schönfelder M, Iavarone F, di Lorenzo G, Kumari S, Gupta A, Sarkar R, Khyriem C, Chawla AS, Sharma A, Sarper N, Chattopadhyay N, Biswal BK, Settembre C, Nagarajan P, Targoff KL, Picard M, Gupta S, Velagapudi V, Papenfuss AT, Kaya A, Ferreira MG, Kennedy BK, Andersen JK, Lithgow GJ, Ali AM, Mukhopadhyay A, Palotie A, Kastenmüller G, Kaeberlein M, Wackerhage H, Pal B, Yadav VK (2023) Taurine deficiency as a driver of aging. Science 380 (6649):eabn9257

Trautwein EA, Hayes KC (1990) Taurine concentrations in plasma and whole blood in humans: Estimation of error from intra- and interindividual variation and sampling technique. Am J Clin Nutr 52 (4):758–764

Veeravalli S, Phillips IR, Freire RT, Varshavi D, Everett JR, Shephard EA (2020) Flavin-containing monooxygenase 1 catalyzes the production of taurine from hypotaurine. Drug Metab Dispos 48 (5):378–385

Yang WS, SriRamaratnam R, Welsch ME, Shimada K, Skouta R, Viswanathan VS, Cheah JH, Clemons PA, Shamji AF, Clish CB, Brown LM, Girotti AW, Cornish VW, Schreiber SL, Stockwell BR (2014) Regulation of ferroptotic cancer cell death by gpx4. Cell 156 (1-2):317–331

Yasunaga M, Matsumura Y (2014) Role of slc6a6 in promoting the survival and multidrug resistance of colorectal cancer. Sci Rep 4:4852

Yildirim Z, Kiliç N, Ozer C, Babul A, Take G, Erdogan D (2007) Effects of taurine in cellular responses to oxidative stress in young and middle-aged rat liver. Ann N Y Acad Sci 1100:553–561

Zhou Z, Zhao Y, Chen S, Cui G, Fu W, Li S, Lin X, Hu H (2022) Cisplatin promotes the efficacy of immune checkpoint inhibitor therapy by inducing ferroptosis and activating neutrophils. Front Pharmacol 13:870178

